# Neural tracking of continuous visual and audiovisual speech reflects the predictability of visual and auditory linguistic units

**DOI:** 10.64898/2026.12.18.775064

**Authors:** Jasmin Riegel, Alexander Wißmann, Dorothea Kolossa, Tobias Reichenbach

## Abstract

Seeing a speaker’s face improves speech comprehension, particularly in noisy environments. Trained lip readers can even understand a talker solely by watching them talk, without hearing the voice. The underlying neural processes employ cortical tracking of acoustic and linguistic speech features. For auditory-only speech, the neural tracking has been shown to reflect predictions of phoneme and word sequences. However, little is known about the role of such predictions in the processing of audiovisual and visual-only speech. Here we recorded magnetoencephalographic (MEG) responses in humans who perceived continuous audiobooks through hearing, vision, or both. We employed linear modeling to relate the neural responses to acoustic and visual features, to the onsets of phonemes and visemes, as well as to their predictability. We find that, for audiovisual speech, neural tracking reflects the predictability of phonemes and visemes in auditory cortex, and that the predictability informs on audiovisual integration. In addition, we identify an early neural response to viseme predictability in visual cortex. This response arises for visual-only speech as well, which also elicits a later response to viseme predictability in auditory cortex. Our findings underline the role of predictions in the multisensory integration of audiovisual speech and uncover an early correlate of the linguistic predictability of lip movements in visual cortex.

## Introduction

In conversations, we usually see the person we are talking to. Seeing the speaker’s face substantially improves speech comprehension, particularly in noisy environments [1, 2]. One reason is that the articulatory mouth movements often precede the corresponding sounds [3, 4], indicating when a sound will occur and which sounds are likely to follow, and thereby helping the brain to anticipate upcoming speech [5].

Visual and audiovisual speech is processed in a network of visual, auditory, and multisensory areas: silent lip reading activates not only visual, but also auditory cortex [6], and the superior temporal sulcus is a central site of audiovisual integration [7, 8]. Seeing the speaker affects the timing and the content of auditory processing: the N1/P2 responses to syllables are reduced and occur earlier [9], the M100 response is accelerated [10], and the latency shift grows with how predictable the syllable is from the lip movements [9].

These effects accord with predictive processing, a framework in which the brain continuously predicts its upcoming sensory input [11, 12]. In hierarchical predictive coding, higher stages send predictions to lower ones, which signal prediction errors, the part of the input that was not predicted. Expected stimuli therefore typically evoke weaker responses than unexpected ones [13], and predictions can concern both the timing and the content of upcoming events [14]. During speech comprehension, listeners have indeed been found to predict upcoming phonemes, words, and meaning [15], and auditory cortex encodes prediction errors rather than a sharpened version of the expected input [16, 17].

Most of these findings were, however, obtained with short, repeated syllables or words whose responses could be averaged. Natural speech is, in contrast, continuous, and the predictability of each sound depends on a context spanning many words. Neural speech tracking makes the investigation of the neural processing of such continuous speech accessible: linear models relate speech features to the neural activity through temporal response functions (TRFs), which separate the contributions of jointly modeled features and quantify the strength and latency of each response [18–20].

Investigating neural tracking of continuous speech has uncovered that auditory cortex tracks the amplitude envelope of the speech signal [19, 21], and that this tracking is enhanced by seeing the matching talking face [22–26]. Cortical activity has also been found to track phonemes, the smallest linguistic speech unit that distinguishes meaning [27], although part of these responses reflects acoustic edges [28]. Audiovisual integration has been observed at the phonetic level, particularly in noise [29], but not consistently for phoneme and word onsets [30]. During silent lip reading, visual cortex tracks the lip movements as well as visemes, the smallest linguistic unit of visual speech [31–33]. Visual and auditory cortex even track acoustic features of the unheard speech [34, 35], and lip-read consonants can be decoded from auditory cortex [36].

Neural speech tracking has also already revealed predictive processing. In particular, phoneme surprisal, a measure of a phoneme’s unexpectedness given the preceding ones, and cohort entropy, the remaining uncertainty about the upcoming phonemes, have been shown to elicit responses in auditory cortex [37]. These responses reflect predictions from both the current word and the wider linguistic context [38]. Word surprisal estimated by language models is also tracked, mainly in temporal and frontal language regions [39–41].

The relation of neural tracking to predictability has, however, so far been only studied during listening to a speech signal alone, without visual input. To which degree neural tracking reflects predictability during the processing of audiovisual speech, as well as during lip reading, remains unclear. Here, we combined magnetoencephalography (MEG) with linear modeling to study the neural tracking of the predictability of phonemes and visemes during continuous visual and audiovisual speech, in both auditory and visual cortex.

## Results

We recorded MEG while participants were presented with an audiobook in four conditions: with the matching video of the speaker (AV-congruent, AV_c_), with a non-matching video of the same speaker (AV-incongruent, AV_i_), with a still image of the speaker (Audio, A), and as a silent video (Video, V; Fig. 1A). Speech comprehension in the three conditions with sound was additionally assessed using matrix sentence test material, i.e., semantically unpredictable sentences of a fixed (matrix) structure.

**Fig. 1.**
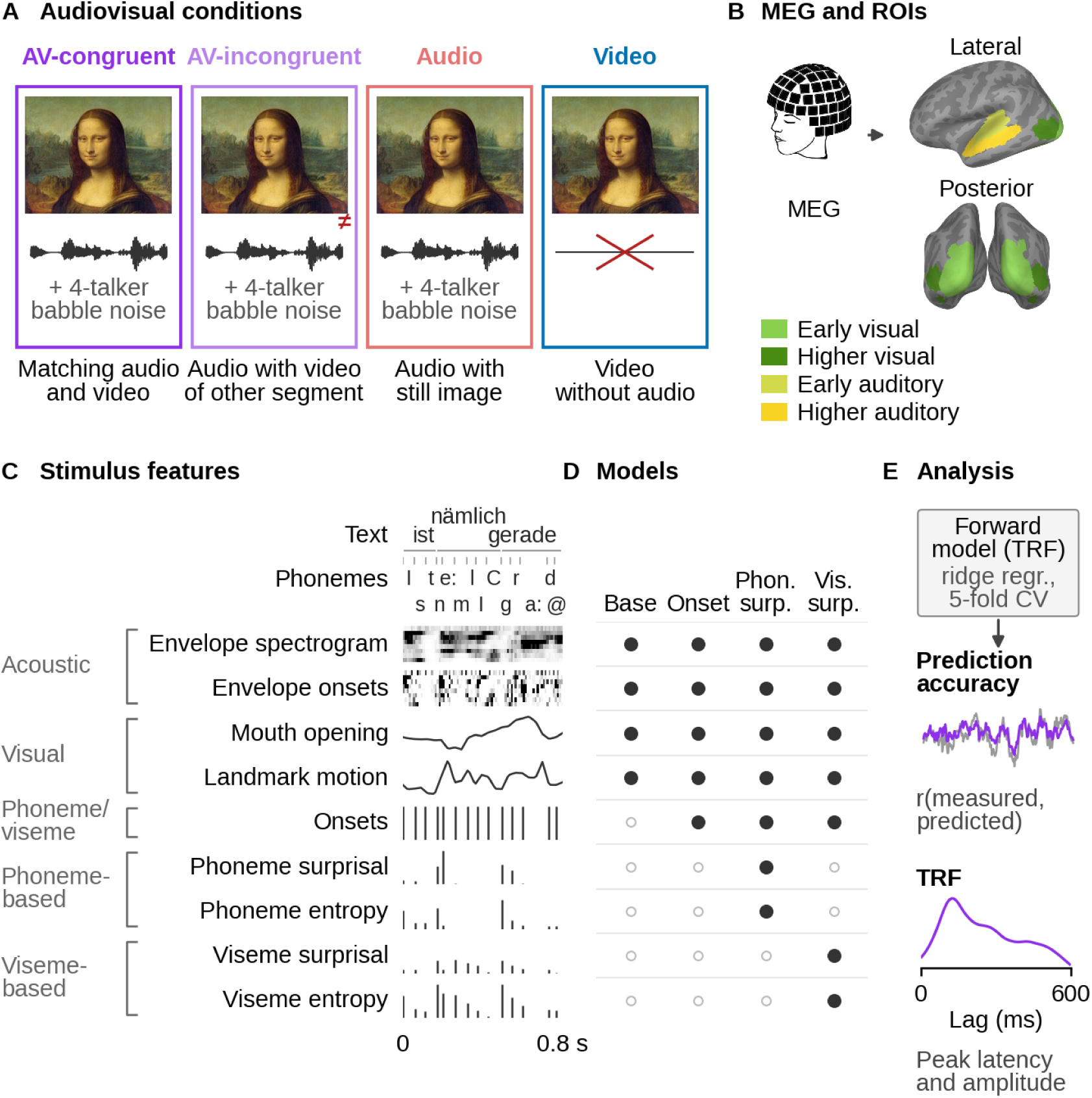
Experimental paradigm and analysis. (*A*) Example frames of the four audiovisual conditions. In the AV-congruent (AV_c_) condition, the audiobook was presented together with the matching video of the speaker. In the AV-incongruent (AV_i_) condition, it was presented together with a video of the same speaker from a different part of the recordings. In the Audio (A) condition, the audio signal was accompanied by a still image of the speaker. In the Video (V) condition, the video was presented without audio. (*B*) The MEG data were source-reconstructed onto a standard brain template. The analysis focused on four regions of interest (ROIs): the early and the higher visual ROI and the early and the higher auditory ROI, shown here in lateral and posterior views. (*C* ) Stimulus features in a 0.9-s excerpt of an audiobook segment. The acoustic features comprised eight frequency bands each. Phoneme/viseme onsets, surprisal, and cohort entropy were represented as impulses at the phoneme onsets. (*D*) Composition of the four nested models. Filled circles mark the features included in a model. (*E*) For each model, participant, and condition, the neural responses at each vertex were predicted from the stimulus features with a linear forward model. The weights of this model across time lags constitute the temporal response function (TRF). The prediction accuracy was quantified as the Pearson correlation coefficient between the measured and the predicted neural signals.

The MEG data were source-reconstructed and analyzed in two visual-associated and two auditory-associated ROIs (Fig. 1B). In particular, the early visual ROI comprised the early visual cortex (V1 - V4). The higher visual ROI consisted of the motion-sensitive MT+ complex with lateral occipital and fusiform areas. The early auditory ROI included the primary and surrounding auditory cortex. The higher auditory ROI comprised the superior temporal sulcus and anterior STG.

From the stimuli, we extracted acoustic, visual, phonemic/visemic, and linguistic features, including the surprisal of phonemes and of visemes (Fig. 1C). Neural tracking of these features was assessed by combining them into four nested models (Fig. 1D). The base model contained the acoustic and visual features, and the onset model additionally contained the phoneme/viseme onsets. The phoneme-surprisal model added surprisal and cohort entropy associated to phoneme prediction. The viseme surprisal utilized the onset model as well, but added surprisal and cohort entropy related to viseme prediction.

For each linear model, we estimated temporal response functions (TRFs) that described the neural responses to the different features across temporal delays. We quantified how well the linear models predicted the neural activity, and analyzed the latencies and amplitudes of the TRF peaks (Fig. 1E).

### Seeing the talker improves speech comprehension

Speech comprehension was assessed with German matrix-test sentences (OLSA) presented in the AV_c_, AV_i_, and A conditions. After each sentence, participants repeated all words they had understood. Speech comprehension of the OLSA sentences differed significantly between the AV_c_ (79.4 *±* 15.2%), AV_i_ (49.7 *±* 13.8%), and A conditions (55.2 *±* 15.6%; mean *±* SD; ANOVA: *p <* 0.001, *η*_p_^2^ = 0.78; Fig. 2A). On average, participants improved their accuracy in speech comprehension in the AV_c_ compared to the AV_i_ condition by 30% (*t*-test: *p*_FDR_ *<* 0.001, *d_z_* = 2.48) and compared to the A condition by 24% (*t*-test: *p*_FDR_ *<* 0.001, *d_z_* = 1.95). Accuracy of Comprehension in the AV_i_ condition did not differ significantly from that in the A condition (*t*-test: *p*_FDR_ = 0.062, *d_z_* = *−*0.44). For the audiobook, comprehension did not differ significantly between the three conditions (Friedman test: *p* = 0.137, *W* = 0.10; Fig. 2B). For the V condition, we measured a lip-reading score that was 54.7 *±* 13.4% (Fig. 2C).

**Fig. 2.**
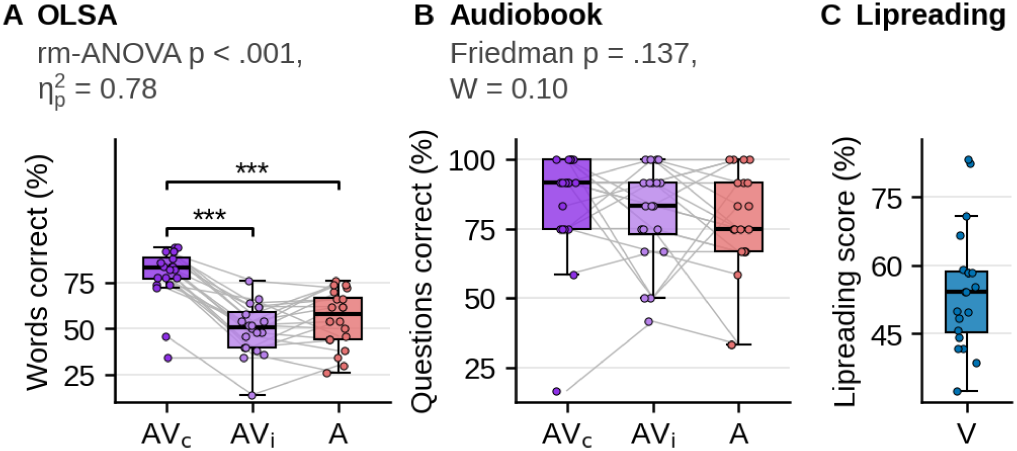
Behavioral results. (*A*) Speech comprehension of the OLSA sentences, quantified as the percentage of correctly repeated words, in the AV_c_, AV_i_, and A conditions. The result of the repeated-measures ANOVA is given above the panel. (*B*) Comprehension of the audiobook, quantified as the percentage of correctly answered questions, in the same three conditions. The result of the Friedman test is given above the panel. (*C* ) Lip-reading scores in the V condition. Each dot represents one participant. Brackets denote significant pairwise comparisons (FDR-corrected; *: *p <* 0.05; **: *p <* 0.01; ***: *p <* 0.001), which were only computed after an omnibus test yielded a significant difference.

### Seeing the talker improves neural tracking

We first assessed how well the four nested models (Fig. 1D) predicted the neural activity in the auditory-associated ROIs.

For each model, we quantified the gain in prediction accuracy, Δ*r*, as the difference between its prediction accuracy and the mean prediction accuracy of its associated noise models (Fig. 3A). The audiovisual gain was assessed by comparing the prediction accuracy in the AV_c_ condition to that of the AV_i_ and the A condition. The comparison between the AV_c_ and the AV_i_ conditions tested for the influence of a matching video rather than an unrelated one. The comparison of the AV_c_ to the A condition assessed the role of a matching and moving video per se.

**Fig. 3.**
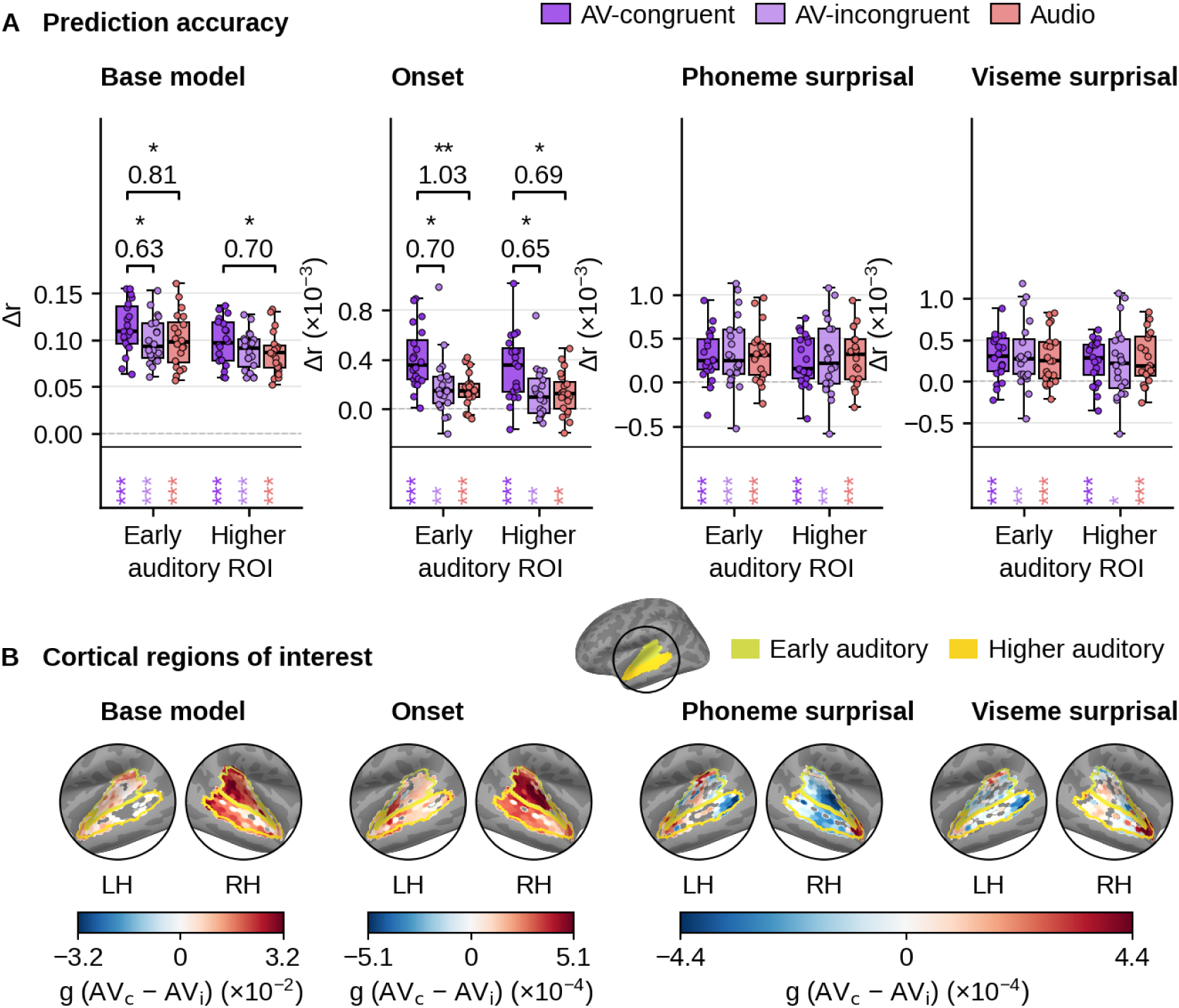
Prediction accuracies in the auditory-associated ROIs. (*A*) Gain in prediction accuracy Δ*r* of the base model, the onset model, the phoneme-surprisal model, and the viseme-surprisal model over their respective noise models in the early and the higher auditory ROI, for the AV_c_, AV_i_, and A conditions. Each dot represents one participant. Asterisks below the boxes denote a Δ*r* significantly greater than zero (one-sided *t*-tests, FDR-corrected). Brackets denote significant differences between the conditions (paired-sample *t*-tests, FDR-corrected), with Cohen’s *d_z_* given below the asterisks. (*B*) Spatial distribution of the audiovisual gain *g* within the auditory-associated ROIs, shown on the inflated cortical surface of the left (LH) and right hemisphere (RH). The audiovisual gain represents the difference in Δ*r* between the AV_c_ and the AV_i_ condition, and was averaged per vertex across participants. *: *p <* 0.05; **: *p <* 0.01; ***: *p <* 0.001.

All four models exceeded their noise models in both auditory ROIs and in all three conditions (*t*-test: all *p*_FDR_ *≤* 0.014; Fig. 3A; Appendix, Table A1). The gain Δ*r* of the base model was significantly larger in the AV_c_ than in the A condition in both ROIs and also larger in the AV_c_ than in the AV_i_ condition in the early auditory ROI (*t*-test: *p*_FDR_ *≤* 0.022, *d_z_ ≥* 0.63). That of the onset model was significantly larger in the AV_c_ than in both the AV_i_ and the A condition in both ROIs (*t*-test: all *p*_FDR_ *≤* 0.013, *d_z_ ≥* 0.65), whereas the AV_i_ and the A condition did not differ significantly (*t*-test: *p*_FDR_ *≥* 0.807). The gains of the two surprisal models did not differ significantly between the conditions.

As the AV_i_ and the A condition did not differ significantly for any model, we quantified the audiovisual gain *g* as the difference in Δ*r* between the AV_c_ and the AV_i_ condition and computed it for each vertex (Fig. 3B). For both the base model and the onset model, the gain extended over both auditory ROIs but appeared more pronounced in the right hemisphere.

### Earlier and stronger responses to phoneme/viseme onsets with a congruent video

The TRFs of the envelope and of the onsets each comprised an early and a late peak (Fig. 4A). In the AV_c_ condition, the envelope TRFs peaked at latencies of about 120 and 230 ms, and the onset TRFs at about 170 and 325 ms (population-level latencies for all conditions in Appendix, Table A2).

**Fig. 4.**
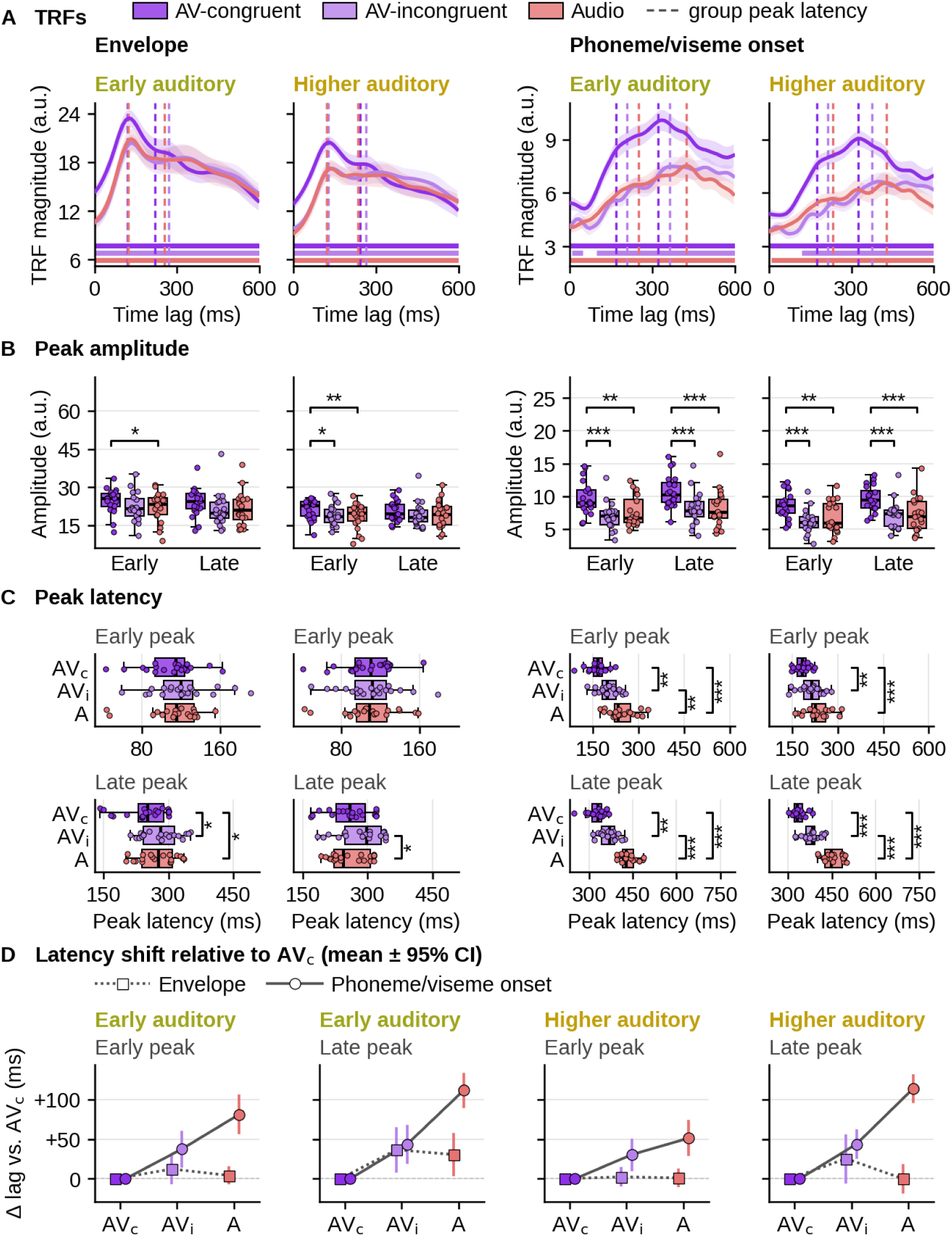
TRFs of the envelope and the phoneme/viseme onsets in the auditory-associated ROIs. (*A*) Population-level TRF magnitudes of the envelope and of the onsets in the early and the higher auditory ROI for the AV_c_, AV_i_, and A conditions. Shaded areas show the standard error of the mean across participants. Dashed vertical lines mark the population-level peak latencies, and bars below the curves indicate time lags with responses above the negative-lag baseline (permutation test, FDR-corrected). (*B*) Peak amplitudes of the early and the late peak. Each dot represents one participant. (*C* ) Peak latencies of the early and the late peak. (*D*) Shift of the individual peak latencies relative to the AV_c_ condition (mean *±* 95% confidence interval across participants). *: *p <* 0.05; **: *p <* 0.01; ***: *p <* 0.001.

For the envelope, the video had only small effects (Appendix, Tables A3 and A4). The early peak was significantly larger in the AV_c_ than in the A condition in both ROIs (*t*-test: *p*_FDR_ *≤* 0.034, *d_z_ ≥* 0.58) and than in the AV_i_ condition in the higher auditory ROI (*t*-test: *p*_FDR_ = 0.027, *d_z_* = 0.61), whereas its latency did not differ significantly (Fig. 4C). The late peak showed no significant pairwise differences in amplitude, but in the early auditory ROI, it occurred about 30–40 ms earlier in the AV_c_ than in the AV_i_ and the A condition (*t*-test: *p*_FDR_ *≤* 0.027, *d_z_ ≥* 0.56).

For the phoneme/viseme onsets, the effects of the congruent video were much stronger and concerned both the amplitude and the latency of the responses. Both peaks were significantly larger in the AV_c_ than in the AV_i_ and the A condition in both ROIs (*t*-test: *p*_FDR_ *≤* 0.002, *d_z_*= 0.93–1.72), whereas the AV_i_ and the A condition did not differ significantly (*t*-test: *p*_FDR_ *≥* 0.34; Fig. 4B). In addition, both peaks occurred significantly earlier in the AV_c_ condition (Fig. 4C, D; Appendix, Table A3): by 30–44 ms compared with the AV_i_ condition (*t*-test: all *p*_FDR_ *≤* 0.004, *d_z_ ≥* 0.76) and by 51–114 ms compared with the A condition (*t*-test: all *p*_FDR_ *<* 0.001, *d_z_ ≥* 1.15). The latencies in the AV_i_ condition lay in between and were significantly shorter than in the A condition by 43–70 ms (*t*-test: all *p*_FDR_ *≤* 0.005, *d_z_ ≥* 0.74), except for the early peak in the higher auditory ROI (*t*-test: *p*_FDR_ = 0.062). Thus, the latencies of the onset responses shifted much more with the visual condition than those of the envelope responses (Fig. 4D).

### Opposite latency shifts for phoneme and viseme surprisal

For viseme surprisal, an early and a late peak were identified in all conditions, at delays of about 185 and 330 ms in the AV_c_ condition (Fig. 5A; Appendix, Table A2). For phoneme surprisal, the late peak was identified in all conditions, whereas the early peak was only identified in the AV_c_ condition and, in the higher auditory ROI, in the AV_i_ condition.

**Fig. 5.**
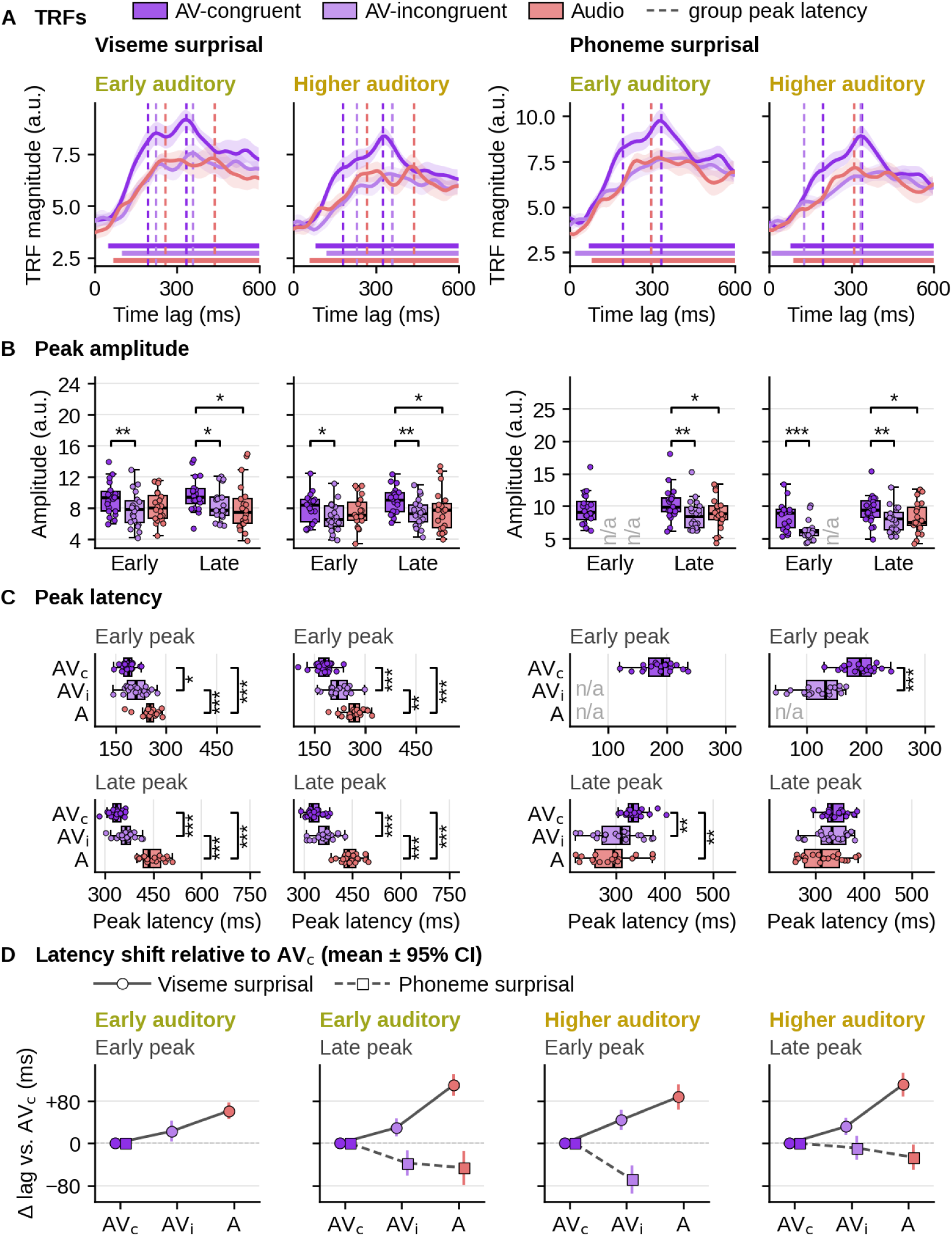
TRFs of viseme surprisal and phoneme surprisal in the auditory-associated ROIs. (*A*) Population-level TRF magnitudes of viseme surprisal and of phoneme surprisal in the early and the higher auditory ROI for the AV_c_, AV_i_, and A conditions. Shaded areas show the standard error of the mean across participants. Dashed vertical lines mark the population-level peak latencies, and bars below the curves indicate time lags with responses above the negative-lag baseline (permutation test, FDR-corrected). (*B*) Peak amplitudes of the early and the late peak. Each dot represents one participant. (*C* ) Peak latencies of the early and the late peak. (*D*) Shift of the individual peak latencies relative to the AV_c_ condition (mean *±* 95% confidence interval across participants). *: *p <* 0.05; **: *p <* 0.01; ***: *p <* 0.001.

The responses to both surprisal features were significantly larger in the AV_c_ than in the AV_i_ condition (*t*-test; viseme surprisal: *p*_FDR_ *≤* 0.026, *d_z_ ≥* 0.62; phoneme surprisal: *p*_FDR_ *≤* 0.008, *d_z_ ≥* 0.79; Fig. 5B; Appendix, Table A4). The late peaks were also significantly larger in the AV_c_ than in the A condition (*t*-test; viseme surprisal: *p*_FDR_ *≤* 0.041, *d_z_ ≥* 0.56; phoneme surprisal: *p*_FDR_ = 0.015, *d_z_ ≥* 0.69). The AV_i_ and the A conditions did not differ significantly in amplitude (*t*-test: *p*_FDR_ *≥* 0.099).

The latencies of the two surprisal features, however, shifted in opposite directions relative to the AV_c_ condition (Fig. 5C, D; Appendix, Table A3). Like the onset responses, the viseme-surprisal responses occurred significantly later in the AV_i_ and the A condition than in the AV_c_ condition, by 23–45 ms and by 62–112 ms, respectively (*t*-test: all *p*_FDR_ *≤* 0.016, *d_z_ ≥* 0.62). The latencies in the AV_i_ condition again lay in between and were significantly shorter than in the A condition by 39–81 ms (*t*-test: all *p*_FDR_ *≤* 0.001, *d_z_≥* 0.91).

The phoneme-surprisal responses, in contrast, occurred earlier in the AV_i_ and the A condition than in the AV_c_ condition. In the early auditory ROI, the late peak occurred earlier in the AV_i_ condition by 37 *±* 45 ms and in the A condition by 46 *±* 63 ms (mean *±* SD; *t*-test: *p*_FDR_ *≤* 0.005, *d_z_ ≥* 0.73). In the higher auditory ROI, the early peak occurred significantly earlier in the AV_i_ than in the AV_c_ condition by 68 *±* 51 ms (*t*-test: *p*_FDR_ *<* 0.001, *d_z_* = 1.34), whereas the latency of the late peak did not differ significantly between the conditions.

### Viseme surprisal gains importance without audio

To test whether the relative contribution of phoneme and viseme surprisal depended on the condition, we compared the gains in prediction accuracy of the phoneme-surprisal and the viseme-surprisal model over the onset model across all four ROIs and conditions (Fig. 6A). Although the gains of the two models did not differ significantly overall (ANOVA, model: *p* = 0.682, *η*^2^_*p*_ = 0.01), their difference depended significantly on the condition (ANOVA, model *×* condition: *p* = 0.022, *η*^2^_*p*_ = 0.15), but not additionally on the ROI (ANOVA, model *×* ROI *×* condition: *p* = 0.967, *η*^2^_*p*_ = 0.02).

**Fig. 6.**
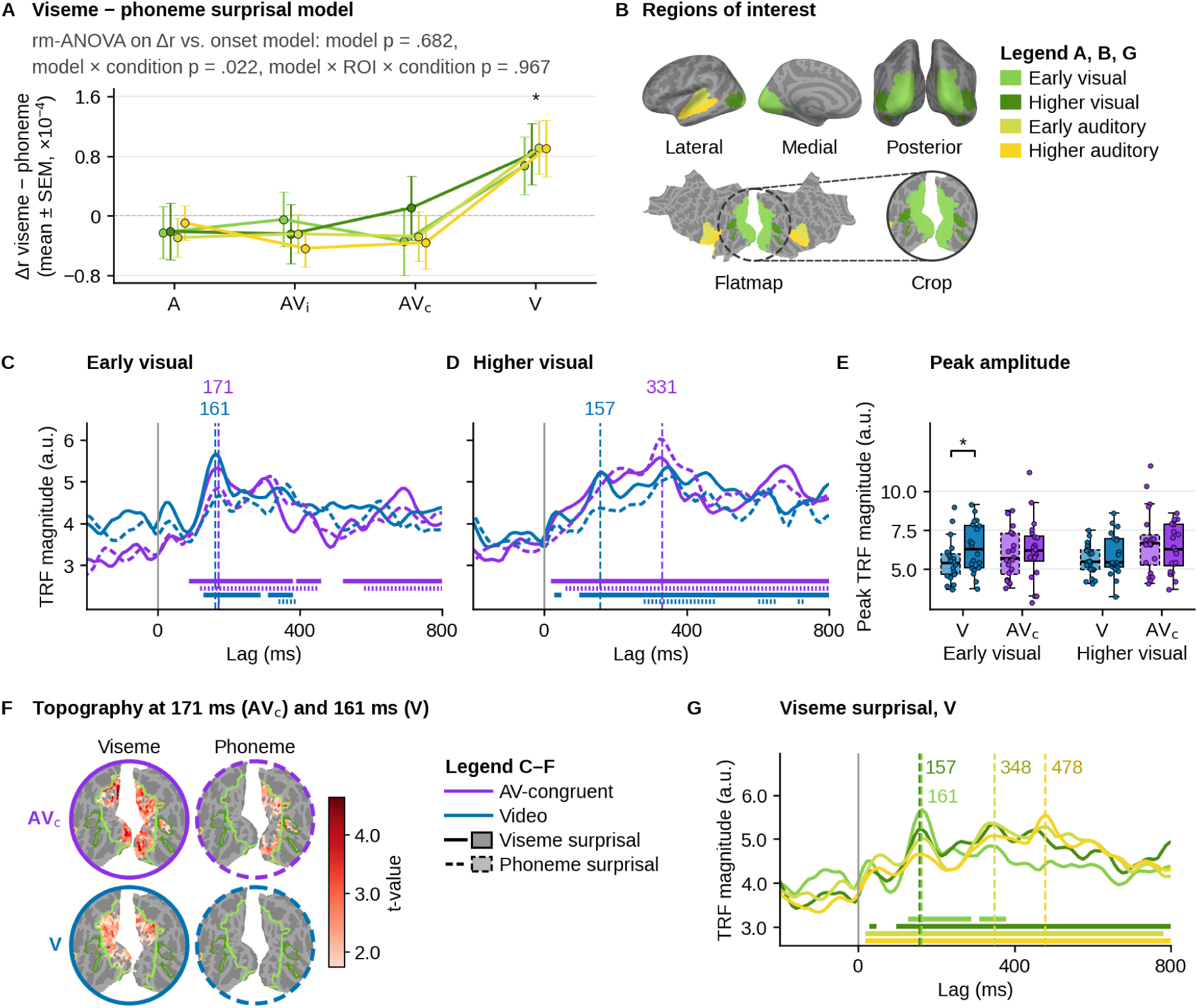
Phoneme and viseme surprisal in the visual-associated ROIs. (*A*) Difference between the viseme-surprisal model and the phoneme-surprisal model in their gain in prediction accuracy over the onset model, for all four ROIs and conditions (mean *±* standard error of the mean across participants). The results of the repeated-measures ANOVA are given above the panel, and asterisks mark conditions in which the two models differed (paired-sample *t*-tests, FDR-corrected). (*B*) Location of the four ROIs on the inflated cortical surface in lateral and medial views of the left hemisphere and in a posterior view, and on the flattened cortical surface of both hemispheres. The circle marks the region shown enlarged in F. (*C*, *D*) Population-level TRF magnitudes of viseme surprisal (solid lines) and phoneme surprisal (dashed lines) in the early (C) and the higher visual ROI (D) for the AV_c_ and the V condition. Dashed vertical lines mark the population-level peak latencies of viseme surprisal in the AV_c_ and the V condition, given in ms above the panels, and bars below the curves indicate time lags with responses above the negative-lag baseline (permutation test, FDR-corrected). (*E*) Peak amplitudes of phoneme and viseme surprisal at the peak latencies of viseme surprisal in the early visual and higher visual ROIs. Each dot represents one participant. (*F* ) Responses to viseme and phoneme surprisal within the visual-associated ROIs outlined in light green (early visual) and dark green (higher visual), at the peak latency of the early visual ROI in the respective condition, shown on the enlarged region from B. Colors show the *t*-values of vertices in significant clusters (cluster-based permutation test). (*G*) Population-level TRF magnitudes of viseme surprisal in the V condition in all four ROIs. Dashed vertical lines mark the peak latency in each ROI, given in ms next to the lines. *: *p <* 0.05.

Follow-up comparisons across the four ROIs showed that the viseme-surprisal model explained significantly more variance than the phoneme-surprisal model in the V condition (*t*-test: *p*_FDR_ = 0.010, *d_z_*= 0.78), whereas the two models did not differ significantly in the three conditions with audio (*t*-test: *p*_FDR_ *≥* 0.478). Notably, in the visual-associated ROIs, neither surprisal model predicted the neural responses significantly better than its noise models in any condition (*t*-test: all *p*_FDR_ *≥* 0.189). As the two models differ only in whether surprisal and cohort entropy were derived from phonemes or visemes, their direct comparison indicates which of the two representations better accounts for the neural responses [20]. Because TRFs can moreover reveal reliable responses to a feature even when it adds no significant predictive power [20], we also analyzed the TRFs of the two surprisal features in the two visual-associated ROIs.

### Viseme surprisal is represented in visual cortex

In the visual-associated ROIs, we determined the peak latencies from the TRFs of viseme surprisal and compared the responses to both surprisal features at these latencies. In the early visual ROI, the viseme-surprisal TRF peaked at a delay of 171 ms in the AV_c_ and at 161 ms in the V condition (Fig. 6C; Appendix, Table A5). In the higher visual ROI, it peaked at latencies of 331 ms in the AV_c_ and at 157 ms in the V condition (Fig. 6D). At these latencies, the response in the early visual ROI was significantly larger for viseme than for phoneme surprisal in the V condition (*t*-test: *p*_FDR_ = 0.021, *d_z_* = 0.71; Fig. 6E). The two features did not differ significantly in the AV_c_ condition or in the higher visual ROI (*t*-test: *p*_FDR_ = 0.291).

To examine the difference in the early visual ROI further, we analyzed its spatial distribution with a cluster-based permutation test. At the peak latency of the early visual ROI, viseme surprisal elicited significant clusters of vertices within the visual-associated ROIs in both conditions (cluster permutation test; AV_c_: 229 vertices in two clusters, *p* = 0.001; V: 194 vertices in two clusters, *p* = 0.001; Fig. 6F). Phoneme surprisal elicited a significant cluster only in the AV_c_ condition (cluster permutation test: 115 vertices, *p* = 0.003), but not in the V condition (cluster permutation test: *p* = 0.253). In the AV_c_ condition, the topographies showed the same pattern as in the V condition, with considerably more activity for viseme than for phoneme surprisal, although the peak amplitudes in the early visual ROI did not differ significantly between the two features. In the V condition, this difference was most evident, as phoneme surprisal elicited no significant cluster (Fig. 6F).

We also computed the neural responses to viseme surprisal for visual-only speech in the auditory-associated ROIs. We then compared the viseme-surprisal TRFs of all four ROIs (Fig. 6G). We found significant responses in both auditory ROIs, although at longer delays than in the visual ROIs. The responses in the early and the higher visual ROI peaked at latencies of 161 and 157 ms, whereas those in the early and the higher auditory ROI peaked later, at delays of 348 and 478 ms. At about 160 ms, the response was most pronounced in the early visual ROI.

## Discussion

We investigated how seeing the speaker shapes the neural processing of continuous speech, from acoustic features to linguistic predictions. We found that a congruent talking face enhanced and accelerated the responses of auditory-associated cortex to phoneme/viseme onsets far more than those to the acoustic envelope. It also enhanced the responses to phoneme and viseme surprisal and aligned them in time, whereas without the congruent video the two responses dissociated. Without sound, viseme surprisal accounted for the neural responses better than phoneme surprisal: visual cortex responded to viseme surprisal at about 160 ms, and auditory cortex only at about 350 to 480 ms.

### Seeing the speaker improves speech comprehension

In background noise, the participants understood substantially more words of the OLSA matrix sentences with the matching video of the speaker than with an incongruent video or a still image, as reported previously [2, 24] and in our earlier studies with the same sentence test [26, 42]. The incongruent video did not improve comprehension compared with the still image, in line with Crosse et al. [23], so that the benefit relied on the congruent articulatory movements rather than on a moving face.

### Seeing the speaker enhances and accelerates the responses to phoneme/viseme onsets

Seeing the congruent video enlarged the responses of the auditory-associated ROIs much more strongly for the phoneme/viseme onsets than for the envelope (Fig. 4B), in line with the enhanced envelope tracking for audiovisual speech [22–24, 26] and with audiovisual integration at the phonetic rather than the spectrogram level in noise [29]. The prediction accuracies showed the same pattern: the onset model yielded the clearest audiovisual gain, although the base model already contained the envelope onsets, the acoustic edges that explain much of the predictive power of phoneme-based features [28]. The mouth movements thus convey information about the phonemes themselves [5, 43]. Haider et al. [30], in contrast, found no visual enhancement of the tracking of phoneme and word onsets, possibly because of differences in the stimuli and in how the visual contribution was quantified.

For neural tracking of the acoustic and visual features, as well as of phoneme/viseme onsets, we found that the audiovisual gain was mainly right-lateralized (Fig. 3B). Such right-hemispheric lateralization has previously been reported for the audiovisual enhancement of envelope tracking in noise [44]. Contextual influences of word predictability, in contrast, have been found to be lateralized to the left hemisphere [39], suggesting that the right-hemispheric gain reflects the audiovisual integration rather than linguistic processing.

Seeing the speaker also accelerated the onset responses, by about 40 ms compared to an incongruent video and by up to about 110 ms compared to audio alone, whereas the envelope responses were hardly delayed (Fig. 4C, D). As the mouth movements typically precede the sound [3, 4], this extends the visual speed-up of the auditory N1/P2 and M100 responses to syllables [9, 10] to continuous speech and to the phonemic level. Because predictable phonemes are processed earlier [27], the visual information may accelerate phonemic processing by making the upcoming phonemes more predictable.

### Seeing the speaker affects the responses to phoneme and viseme surprisal

Seeing the matching video also enlarged the TRF peaks for phoneme and viseme surprisal in the two auditory-associated ROIs (Fig. 5B). These enhanced TRF peaks, however, were not accompanied by an audiovisual gain in prediction accuracy. As TRFs can reveal responses to a feature that adds no significant predictive power [20], we still analyzed them further. Seeing the matching mouth movements presumably renders the predictions about upcoming speech more precise, so that deviations from these predictions elicit stronger surprisal responses. In line with this, it has previously been reported that prior knowledge and the sensory evidence interact in the neural representations of prediction errors during speech perception [16, 17].

Like the onset responses, the viseme-surprisal responses were delayed when the matching video was not available (Fig. 5C, D). For stimulation with a congruent video, the phoneme- and the viseme-surprisal responses peaked at similar latencies (Fig. 5A), suggesting that the auditory and the visual information were integrated into a common estimate of how unexpected the incoming speech was. Without the matching video, the two features dissociated: the viseme-surprisal responses retained two peaks shifted to later latencies, whereas the phoneme-surprisal responses were broader, mostly lacked the early peak, and their late peak occurred earlier than or at the same time as for a congruent video (Fig. 5A, C).

This dissociation may arise from the different phonetic features that the two units reflect. Phonemes differ in place of articulation, manner of articulation, and voicing, of which the lips reveal the place of articulation well, the manner of articulation hardly, and voicing not at all [5, 45]. Viseme classes thus mainly reflect the place of articulation, which the matching video conveys before the corresponding sound [3] and which determines how strongly seeing the speaker speeds up the auditory responses [9]. Without the video, the place of articulation has to be derived from the acoustics, where it is particularly vulnerable to background noise [46], which may delay the viseme-surprisal responses. Phoneme identity, in contrast, additionally depends on the manner of articulation and voicing, which are mainly conveyed by the sound, so that the late phoneme-surprisal response may depend less on the video, whereas its early peak in the AV_c_ condition may reflect the part of the prediction that the visible place of articulation already resolves. As both features are derived from the same word probabilities, this dissociation is a robust finding: the two features capture different aspects of speech processing. Their similar latencies when stimulating with a congruent video therefore reflect audiovisual integration and not merely the correlation between phonemes and visemes.

Interestingly, this latency effect differed from the enhancement of the response strength. For the onsets and viseme surprisal, the latencies obtained for stimulation with an incongruent video lay between those for a congruent video and the audio-only signal, whereas the amplitudes, like speech comprehension, increased only with the congruent video. A moving face thus shortened the latencies even when it did not match the speech, possibly as a general temporal cue: seeing the speaker shortens the auditory M100 latency irrespective of audiovisual congruence. Only matching articulatory information, in contrast, enhanced the responses.

### Viseme-level predictions are processed in visual cortex

During silent lip reading, visual cortex represents phonological information [31, 32] and viseme categories [33]. Visual cortex thus draws on linguistic knowledge when processing visual speech. We therefore tested whether it also processes linguistic predictions, and whether these are based on visemes or on phonemes.

Across all ROIs, the viseme-surprisal model predicted the neural responses significantly better than the phoneme-surprisal model for visual speech, whereas the two models performed similarly when sound was included (Fig. 6A). The brain thus appears to adapt the basis of its predictions to the available sensory information. As several phonemes look alike on the lips [45], predictions formed from lip movements alone can only concern the viseme classes that the observer perceives, whereas with sound, they can additionally draw on the heard phonemes, so that both types are integrated and harder to separate. Such a shift is expected if the brain weights each sensory cue by its reliability [47], and prior knowledge and sensory clarity indeed interact in early prediction-error representations of speech [16, 17].

In the early visual ROI, viseme surprisal elicited a response at a delay of about 160 to 170 ms for both the congruent audiovisual and the visual-only speech (Fig. 6C, D). At this latency, the response to viseme surprisal was significantly larger than that to phoneme surprisal without the audio stimulus, and only viseme surprisal elicited significant clusters in the visual-associated ROIs (Fig. 6E, F). Responses to linguistic surprisal have so far been found mainly in temporal and frontal language regions, even during movie viewing [37, 41, 48, 49], with some extension into the posterior fusiform gyrus [48] and occipital cortex [39] during listening. To our knowledge, however, responses of visual cortex to the linguistic predictability of visual speech have not been shown before. Our findings demonstrate that visual cortex not only represents visemes but also predictions of upcoming linguistic speech units.

In response to congruent audiovisual speech, the topographies for viseme and phoneme surprisal in visual cortex showed the same pattern as for visual-only speech, although the peak amplitudes did not differ significantly (Fig. 6F). Phoneme surprisal also elicited a significant cluster, with about half as many vertices as viseme surprisal (Fig. 6F). Visual cortex thus appears to process viseme-level predictions also during audiovisual speech, where they may be integrated with predictions from the heard speech and become less distinct, in line with our earlier finding of similar latencies of the two surprisal responses in the auditory-associated ROIs (Fig. 5A). Because the evoked neural response to viseme surprisal occured somewhat earlier in the early visual ROI, at a delay of about 170 ms, than in the early auditory ROI, at a latency of about 180 ms, the early surprisal response in early visual cortex does presumably not yet involve the audio signal and audiovisual integration. Instead, this early surprisal responses presumably originates from the same neural processing as in the case of visual speech described above.

In the higher visual ROI, the neural tracking of phoneme and viseme surprisal emerged at a longer delay of about 330 ms. Because such a late response was absent for visual speech, it may reflect audiovisual integration. That information from the heard speech reaches visual cortex is indeed supported by stronger responses of primary visual cortex to comprehensible than to backward spoken sentences [50] and by a stronger phase-locking of visual cortex to the auditory speech envelope when the speaker is visible [51].

### During lip reading, viseme surprisal reaches auditory cortex after visual cortex

Without sound, the auditory-associated ROIs nevertheless responded to viseme surprisal, at delays of about 350 ms in the early and 480 ms in the higher auditory ROI (Fig. 6A, G). That visual speech reaches auditory cortex is well established: silent lip reading activates auditory cortex [6], which tracks acoustic features of the unheard speech [34, 35], and lip-read consonants can be decoded from auditory cortex with a representation that partly resembles that of heard phonemes [36]. However, responses of auditory cortex to linguistic predictability in visual-only speech have not been reported before.

The responses to viseme surprisal occurred considerably later than those in visual cortex, at about 160 ms, and also later than the early surprisal responses in the auditory-associated ROIs during audiovisual speech, at about 180 to 190 ms (Fig. 5A, Fig. 6G). As the responses in the visual-associated ROIs preceded those in the auditory-associated ROIs by about 190 ms and were most pronounced in early visual cortex, they are unlikely to reflect leakage from auditory cortex. Without sound, the viseme-level predictability was hence reflected first in visual and only then in auditory cortex.

This finding may appear to contrast with results from intracranial recordings in which the identity of lip-read consonants could be decoded from the superior temporal gyrus already around the sound onset, slightly earlier than that of heard consonants [36]. The two findings concern different aspects of visual speech, however. Decoding viseme identity requires only the visible articulation of an isolated word. Viseme surprisal, in contrast, requires the viseme to be evaluated against predictions from the current word and the preceding sentence context. The latter step likely takes additional processing time.

Visual speech may thus reach auditory cortex in two stages: a fast stage that conveys the timing and identity of the articulatory gestures [10], and a slower stage that conveys their linguistic predictability, as observed here. Such a slower stage is consistent with an indirect route via higher-level areas proposed to convey the phonological content of the mouth movements [10]. The viseme-level predictions may arise in the visual pathway, which has been proposed to represent visual speech from phonetic features up to words [52], or be formed in higher-level areas such as the superior temporal sulcus and fed back to both visual and auditory cortex [10].

### Conclusions

Our results show that the brain predicts upcoming speech not only from what it hears but also from what it sees. Seeing the speaker accelerated the cortical responses to phonemes by up to about 110 ms and aligned the responses to phoneme- and viseme-level surprisal in time, revealing audiovisual integration at the level of linguistic predictions. Strikingly, visual cortex itself tracked how predictable the seen mouth movements were, at a delay of about 160 ms and earlier than auditory cortex, both during lip reading and during audiovisual speech. Visual cortex therefore does not merely relay lip movements but contributes to linguistic prediction. These findings establish audiovisual speech comprehension as a multisensory predictive process in which visual cortex takes part from an early processing stage.

## Materials and Methods

### Participants and ethics

We recruited 23 healthy, right-handed native German speakers with self-reported normal hearing, normal or corrected-to-normal vision, and no history of neurological disorders. Three participants were excluded (two because of technical problems during stimulus presentation, one for not meeting the inclusion criteria for MEG recordings), such that data from 20 participants (10 female, 10 male; aged 20–32 years, mean *±* SD: 25.4 *±* 3.3 years) were analyzed. All participants gave written informed consent prior to the measurement and were compensated for their participation. The study was granted ethical permission by the ethics board of the University Hospital Erlangen (registration no. 22-361-S).

### Stimuli

As continuous speech material, we used the second chapter of the German audiobook *“Oma lässt grüßen und sagt, es tut ihr leid”* by Fredrik Backman. The text was read by a male native German speaker, who was filmed in a talking-head format while reading. The videos had a frame rate of 30 fps and an audio sampling rate of 96 kHz. The chapter was divided into 17 segments with an average duration of about 105 s each (range 80–140 s).

In addition, to test speech comprehension, we employed five-word matrix sentences from the Oldenburg sentence test (OLSA) [53], spoken by the same speaker. These syntactically correct but semantically unpredictable sentences consist of a name followed by a verb, a number, an adjective, and an object, with ten possible words for each position.

From both the audiobook segments and the OLSA sentences, we created four audiovisual conditions. In the AV-congruent (AV_c_) condition, the audio signal was presented together with the corresponding video of the speaker. In the AV-incongruent (AV_i_) condition, the audio signal was combined with a video of the same speaker from a different, randomly selected part of the recordings. In the Audio (A) condition, the audio signal was accompanied by a still image of the speaker. In the Video (V) condition, the video was presented without any audio signal.

All audio signals were mixed with four-talker babble noise. Since the benefit of seeing the speaker’s face depends on the noise level, with the largest benefit occurring when the auditory signal is difficult to understand [2], the signal-to-noise ratios (SNRs) were determined in a pilot study with four participants. For the OLSA sentences, the SNR was chosen such that approximately 50% of the words were understood in the A condition, which resulted in an SNR of *−*4 dB. For the audiobook, the SNR was set such that understanding the segments in the A condition required considerable effort, while adding the video of the speaker increased comprehension. This resulted in an SNR of +1 dB. Both SNRs were kept constant across all participants.

### Experimental design

Each participant took part in a single experimental session of about 50 minutes. Prior to the measurement, participants were informed about the different audiovisual conditions, including the AV_i_ condition. They were instructed to always look at the screen, even when the video did not match the audio signal.

The experiment started with 12 OLSA sentences in the A condition, presented without noise at first and then with increasing noise levels up to an SNR of *−*4 dB, to familiarize participants with the sentence material. Subsequently, 30 OLSA sentences were presented in the AV_c_, AV_i_, and A conditions (10 sentences per condition) in a random order. After each sentence, participants verbally repeated all words they had understood.

Participants then listened to the audiobook. The first segment was presented without noise as an introduction and was not used for the analysis. The remaining 16 segments followed in their chronological order and were assigned to the four conditions in a pseudo-randomized manner: within each successive group of four segments, every condition occurred exactly once. Each participant was thus presented with four audiobook segments per condition.

After each segment in the AV_c_, AV_i_, and A conditions, participants answered three comprehension questions about its content, each with three answer options. In the V condition, participants performed a lip-reading task instead: before each segment, one of the three main characters of the story (“Mama”, “Oma”, or “Elsa”) was randomly selected, and participants were asked to count how often the name was mentioned. After the segment, they reported the number.

### Data acquisition and preprocessing

MEG data were recorded with a 248-channel whole-head system (4D-Neuroimaging) at a sampling rate of 1,017.25 Hz while participants lay in a supine position. Visual stimuli were projected onto a screen above the participant’s head, and the audio and video signals were synchronized with the MEG data with an accuracy of at least 1 ms (Appendix, Section A1). Offline, power-line noise and its harmonics were removed in MNE-Python [54], and the data were resampled to 100 Hz and high-pass filtered at a cut-off frequency of 0.05 Hz.

### Source reconstruction and regions of interest

Source activity was estimated on a cortical surface source space (ico4 spacing, 5,124 vertices) of the FreeSurfer “fsaverage” template brain [55], co-registered to each participant’s digitized head shape, with a linearly constrained minimum variance (LCMV) beamformer [56] (Appendix, Section A2).

Source activity was extracted for visual, temporal, and auditory areas of the HCP-MMP1.0 multimodal parcellation [57], mapped onto the fsaverage template. For the analysis, we combined these areas into four regions of interest (ROIs), each comprising the respective areas of both hemispheres: an early visual ROI (V1, V2, V3, V3A, V3B, and V4; 366 vertices), a higher visual ROI (FFC, LO1–LO3, V4t, MT, MST, and FST; 96 vertices), an early auditory ROI (A1, LBelt, MBelt, PBelt, RI, A4, and A5; 147 vertices), and a higher auditory ROI (STSdp, STSvp, STSda, STSva, STGa, and TA2; 130 vertices).

The ROIs were chosen to cover the regions in which audiovisual speech processing is expected: silent lip reading activates auditory cortex [6], the superior temporal sulcus is a central site of audiovisual integration [7, 8] and borders a region selective for visual speech [52], and visual cortex tracks the lip movements [25] and carries phonological information derived from lip reading [31–33]. Beyond early visual areas, the MT+ complex as well as lateral occipital and fusiform areas contribute to the perception of visible speech [52]. We therefore distinguished between an early and a higher stage in both the auditory and the visual system.

### Behavioral analysis

For the OLSA sentences, speech comprehension was quantified as the percentage of correctly repeated words per condition. For the audiobook, comprehension was quantified as the percentage of correctly answered questions per condition. In the V condition, we computed a lip-reading score from the counting task. For each segment, the absolute difference between the reported number *n*_rep_ and the actual number *n*_true_ of occurrences of the target name was related to the actual number, yielding a score of max(0, 1 *− |n*_rep_ *− n*_true_*|/n*_true_). For the audiobook and the lip-reading task, all scores were averaged over the four segments presented in the respective audiovisual condition.

### Stimulus features

We extracted acoustic, visual, and linguistic features from the audiobook segments, all at a sampling rate of 100 Hz to match the MEG data.

*Acoustic features.* We computed the envelope spectrogram in eight gammatone frequency bands between 20 and 5000 Hz [58] and, as a second acoustic feature, the envelope onsets as its half-wave rectified temporal derivative (Appendix, Section A3).

*Visual features.* From facial landmarks extracted with the OpenFace toolkit [59], we computed the mouth opening as the area enclosed by the inner lip landmarks and the landmark motion as the mean frame-to-frame displacement of all facial landmarks.

*Phoneme/viseme onsets.* The timing of words and phonemes was obtained through forced alignment with WebMAUS [60] and subsequently corrected manually. The onset feature consisted of unit impulses at the onset of each phoneme. As each phoneme corresponds to a viseme, these impulses mark the onsets of both phonemes and visemes; we therefore refer to this feature as phoneme/viseme onsets, or onsets for short.

*Phoneme surprisal and cohort entropy.* Following Heilbron et al. [41], we quantified how predictable each phoneme was given both the preceding phonemes of the current word and the preceding linguistic context. At each word position, the German GPT-2 language model dbmdz/german-gpt2 [61] assigned a probability to each entry of the German pronunciation lexicon Phonolex [62] (about 56,000 entries), given all preceding words of the audiobook segment. The probability of a word was approximated by the probability of its first sub-word token. For each phoneme *φ_k_* at position *k* of a word, we determined the cohort *C_k_* of all lexicon words whose phoneme sequence matched the first *k −* 1 phonemes of the word, such that the cohort of the first phoneme comprised the entire lexicon. With *P* (*w*) denoting the GPT-2 probability of word *w* given the preceding context, phoneme surprisal was computed as the negative base-2 logarithm of the probability of the actual phoneme,

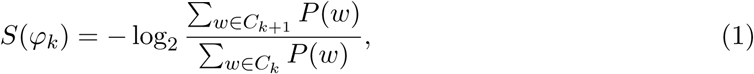

in which *C_k_*_+1_ is the cohort that remains after phoneme *φ_k_*. Cohort entropy quantified the remaining uncertainty about the word identity after the current phoneme, computed from the GPT-2 probabilities renormalized within the remaining cohort [37] (Appendix, Eq. A1). Both features were represented as impulses at the respective phoneme onsets, scaled by their values.

*Viseme surprisal and cohort entropy.* To capture predictions based on visual speech, we computed analogous features on the level of visemes, the smallest visually distinguishable units of speech. Each phoneme was assigned to one of eleven viseme classes, adapted to German from the phoneme equivalence classes of Auer and Bernstein [45], which were also used by Nidiffer et al. [33], which group postalveolar fricatives and affricates as in the German viseme set of Weiss and Aschenberner [63]. The phoneme sequences of all lexicon words were translated into viseme sequences, such that words with different phonemes but identical visemes, such as words starting with /b/, /p/, or /m/, fell into the same cohort. Viseme surprisal and viseme cohort entropy were then computed in the same way (Eq. 1; Appendix, Eq. A1), with cohorts defined by viseme instead of phoneme sequences and the same GPT-2 probabilities, and represented as scaled impulses at the phoneme onsets.

*Features in the AV*_i_ *and V conditions.* All features were derived from the original recording of the presented audio signal, or, in the V condition, of the presented video. The visual features of the AV_i_ condition thus stemmed from the unseen original video, and the acoustic and linguistic features of the V condition from the unheard audio signal. In control analyses, features derived from the video presented in the AV_i_ condition yielded no responses above noise level.

### Linear forward models

We used linear forward models to predict the source-reconstructed neural activity at each vertex from the time-lagged stimulus features [18]. The TRFs were estimated with ridge regression in the stimulus–brain mapping toolbox sPyEEG [64] (Appendix, Section A4). Features and MEG data were z-scored and concatenated across the four audiobook segments of each condition, separately for each participant. The TRFs comprised time lags between *−*500 and 1,500 ms. Prediction accuracies were obtained from separate models with the same features but restricted to time lags between 0 and 600 ms, a range that comprises all TRF peaks analyzed here, using five-fold cross-validation and a regularization parameter of *λ* = 100 for all models, conditions, and participants. Prediction accuracy was quantified as the Pearson correlation coefficient between the predicted and the measured neural signals in the testing folds, averaged across folds and across all vertices of each ROI.

*Model hierarchy.* We computed four models with an increasing number of features (Fig. 1C, D). The base model contained the envelope spectrogram, the envelope onsets, the mouth opening, and the landmark motion. The onset model additionally contained the phoneme/viseme onsets. The phoneme-surprisal model added phoneme surprisal and phoneme cohort entropy to the onset model. The viseme-surprisal model added viseme surprisal and viseme cohort entropy to the onset model, and thus acted in parallel to the phoneme-surprisal model.

*Noise models.* To assess whether a model explained neural variance beyond chance, we computed 20 noise models for each model and participant. In each noise model, the features that the respective model added to the next smaller model were replaced by a noise version, while all other features were kept intact. For the acoustic and visual features and the onsets, the noise version was obtained by independent random circular shifts of the feature time series. For the surprisal and entropy features, the timing of the phoneme onsets in the noise version was preserved, but the value at each onset was replaced by a random value drawn from a uniform distribution between the smallest and the largest non-zero value of the original feature.

*Gain in prediction accuracy and audiovisual gain.* For each model, participant, ROI, and condition, we quantified the gain in prediction accuracy, Δ*r*, as the difference between the prediction accuracy of the model and the mean prediction accuracy of its 20 noise models.

A larger value of Δ*r* in the AV_c_ than in the AV_i_ or the A condition indicated an audiovisual gain. In particular, the comparison between the AV_c_ and the AV_i_ condition, which shared the audio signal and the presence of a moving face, isolated the contribution of the matching visual signal. The comparison between the AV_c_ and the A condition additionally tested for an effect of a moving face.

Because the neural tracking in the AV_i_ and in the A condition was very similar, for the spatial maps we quantified the audiovisual gain *g* as the difference in Δ*r* between the AV_c_ and the AV_i_ condition: *g* = Δ*r*(AV_c_) *−* Δ*r*(AV_i_).

### TRF peak analysis

We analyzed the TRFs of one feature per level of processing: the envelope spectrogram for the acoustic level, the onsets for the phoneme/viseme level, and phoneme and viseme surprisal for the linguistic level. The remaining features served as control features or, for cohort entropy, yielded TRFs very similar to those of surprisal (Appendix, Section A5).

We analyzed the magnitude of the TRFs, that is, their absolute value averaged across the vertices of each ROI. For the envelope spectrogram, the TRFs were averaged across the eight frequency bands before the absolute value was taken. Population-level TRFs were obtained by averaging these magnitudes across participants.

To identify overlapping peaks, we decomposed each population-level TRF, separately for each feature, ROI, and condition, into a linear baseline plus one or two Gaussian components, with the number of components selected by the Bayesian information criterion (Appendix, Section A6). Individual peak latencies were obtained by fitting the same model to each participant’s TRF, with each component constrained to within *±*80 ms of the population-level latency, and individual peak amplitudes as the maximum of the TRF magnitude within *±*80 ms of the population-level peak latency. In the visual-associated ROIs and, for comparison, in the auditory-associated ROIs in the V condition, the population-level TRF of viseme surprisal was decomposed in the same way between 50 and 600 ms, and its highest component determined the peak latency for both surprisal features.

### Statistical analysis

Unless stated otherwise, conditions were first compared with a repeated-measures analysis of variance (ANOVA), and pairwise comparisons with paired-sample *t*-tests were performed only if the ANOVA was significant (ANOVA results in Appendix, Tables A1, A3, and A4). The *p*-values of pairwise comparisons were corrected with the false discovery rate (FDR) procedure [65]. As effect sizes, we report Cohen’s *d_z_* for *t*-tests, the partial *η*^2^ for ANOVAs, and Kendall’s *W* for Friedman tests.

*Behavioral data.* OLSA comprehension was compared across the AV_c_, AV_i_, and A conditions. The audiobook comprehension scores, which were based on only a few questions and close to ceiling, were compared with a Friedman test followed by Wilcoxon signed-rank tests.

*Prediction accuracies.* For each model, participant, ROI, and condition, Δ*r* was the prediction accuracy minus the mean prediction accuracy of the 20 corresponding noise models. Δ*r >* 0 was tested with one-sided one-sample *t*-tests, with FDR correction across conditions and ROIs, separately for the auditory- and the visual-associated ROIs. The audiovisual gain was assessed for each model with an ANOVA with the factors condition (AV_c_, AV_i_, A) and ROI, with FDR correction of the pairwise comparisons across the three pairs and two ROIs. For the spatial maps, we computed Δ*r* at each vertex, subtracted the AV_i_ from the AV_c_ condition to obtain the audiovisual gain, and averaged across participants; these maps are descriptive.

*Phoneme versus viseme surprisal.* To compare the two surprisal models, we computed for each model, participant, ROI, and condition its gain in prediction accuracy over the onset model, that is, the difference between the prediction accuracies of the surprisal model and the onset model. The gains were compared with an ANOVA with the factors model (phoneme surprisal, viseme surprisal), ROI, and condition. A significant interaction of model and condition was followed up with paired-sample *t*-tests between the two models in each condition, with the gains averaged across the four ROIs and FDR correction across the four conditions.

*Temporal response functions.* Population-level TRFs were tested at each positive lag against a null distribution of averaged, randomly drawn negative-lag values (2,000 repetitions), with FDR correction across lags. Peak latencies and amplitudes in the auditory-associated ROIs were compared across the AV_c_, AV_i_, and A conditions with an ANOVA for each feature, ROI, and peak; peaks identified in only two conditions were compared directly. The pairwise comparisons of latencies and of amplitudes were each FDR-corrected across all features, ROIs, and peaks. In the visual-associated ROIs, the peak amplitudes of phoneme and viseme surprisal were compared in the AV_c_ and the V condition, with FDR correction across the two ROIs and conditions. Their spatial distribution was tested with a one-sided cluster-based permutation test [66] (2,000 sign flips; cluster-forming and cluster-level threshold *p <* 0.05) on the mean TRF magnitude within *±*20 ms of the peak latency of the early visual ROI minus the mean at negative lags, separately for each feature and condition.

### Use of AI tools

The authors used the large language model Claude (Anthropic; [Opus 5.5]) to assist with writing the manuscript text and the code. All code, results, and text were reviewed and verified by the authors, who take full responsibility for the content of this article.

## Data, Materials, and Software Availability

The data are openly available on Zenodo (10.5281/zenodo.24742602 and 10.5281/zenodo.24775737).

## Supporting information

All supplementary material

## Acknowledgments

This project was supported by the German Science Foundation (DFG, project number 523344822).

## Author contributions

J.R. and T.R. designed research; J.R. performed research; A.W. and D.K. contributed new analytical tools; J.R., A.W., D.K., and T.R. analyzed the data and wrote the paper.

## Competing interests

The authors declare no competing interests.

## Notes

https://zenodo.org/records/24742602

### Competing Interest Statement

The authors have declared no competing interest.

