## Supplementary material for "Neural tracking of continuous visual and audiovisual speech reflects the predictability of visual and auditory linguistic units": All supplementary material

Corresponding author: tobias.j.reichenbach@fau.de


This appendix includes:

- Supplementary methods (Sections A1 to A6)
- Tables A1 to A5
- References

### Appendix

#### A1. Data acquisition and stimulus presentation

MEG data were recorded with a 248-channel whole-head system (4D-Neuroimaging) at a sampling rate of 1,017.25 Hz. Participants lay in a supine position in a magnetically shielded chamber. The system used a calibrated linear weighting of 23 reference sensors developed by 4D Neuroimaging (San Diego, CA, USA) to correct for environmental noise. The head shape and five fiducial landmarks were digitized using a Polhemus system before the measurement. The data were recorded without an online high-pass filter (DC) and with an analog low-pass filter at 200 Hz. Offline, power-line noise and its harmonics were removed in MNE-Python [1], and the data were resampled to 100 Hz and high-pass filtered at 0.05 Hz.

Auditory stimuli were delivered via a custom-built system [2]. Precise temporal alignment between stimuli and MEG data was ensured by recording the stimulus signal through an MEG input channel and synchronizing it with the presented audio signal via cross-correlation, achieving an accuracy of at least 1 ms. Visual stimuli were projected onto a screen above the participant's head. A constant audio–visual delay introduced by the presentation system was measured and corrected for [3].

#### A2. Source reconstruction

Source reconstruction was performed in MNE-Python using the FreeSurfer “fsaverage” template brain [4]. The template was co-registered to each participant's head through rotation and translation, first by aligning the five digitized fiducial landmarks and then by fitting the digitized head shape. We employed a cortical surface source space with ico4 spacing (5,124 vertices across both hemispheres) and a boundary element model (BEM) for the forward computation. Source activity was estimated with a linearly constrained minimum variance (LCMV) beamformer [5], using the empirical covariance matrix of the MEG data and a noise covariance matrix obtained from an empty-room recording. The source orientation was constrained to the normal of the cortical surface, and the filters were normalized for unit noise gain.

### A3. Stimulus features

*Acoustic features.* The envelope spectrogram was computed with an eight-band gammatone filterbank with center frequencies between 20 and 5,000 Hz, equally spaced on the equivalent rectangular bandwidth (ERB) scale, using the `gtgram` function of the Python `gammatone` package [6]. The energy in each band was averaged within time windows with a step size of 10 ms and compressed with an exponent of 0.6 to approximate the loudness perception of the auditory system. The envelope onsets were computed as the first temporal derivative of each band of the envelope spectrogram, half-wave rectified to retain only increases in energy.

*Visual features.* Facial landmarks were extracted from the videos with the OpenFace toolkit [7]. The mouth opening was computed in each video frame as the area of the polygon spanned by the six inner lip landmarks (landmarks 61–63 on the upper lip and 65–67 on the lower lip), using the shoelace formula. Landmark motion was computed as the mean Euclidean displacement of all 68 facial landmarks between consecutive frames. Both visual features were interpolated to 100 Hz.

*Cohort entropy.* Cohort entropy quantified the remaining uncertainty about the word identity after the current phoneme $\varphi_k$ [8],

$$H(\varphi_k) = -\sum_{w \in C_{k+1}} \tilde{P}(w) \log_2 \tilde{P}(w), \qquad \tilde{P}(w) = \frac{P(w)}{\sum_{v \in C_{k+1}} P(v)}, \tag{A1}$$

in which $C_{k+1}$ is the cohort that remains after phoneme $\varphi_k$ and $\tilde{P}(w)$ is the GPT-2 probability of word $w$ renormalized within this cohort, that is, divided by the summed probability of all words $v$ in the cohort. Viseme cohort entropy was computed in the same way, with cohorts defined by viseme instead of phoneme sequences. Words that were not contained in the lexicon received no values for surprisal and cohort entropy.

### A4. Linear forward models

The linear mapping between the $i$th feature $x_i(t)$ at time $t$ and the MEG response $y^{(j)}(t)$ at vertex $j$ was formulated using weights at different time lags [9]:

$$y^{(j)}(t) = \sum_{\tau, i} w_i^{(j)}(\tau)\, x_i(t - \tau) + \varepsilon^{(j)}(t), \tag{A2}$$

in which $x_i(t - \tau)$ is the $i$th feature at time lag $\tau$, the weight $w_i^{(j)}(\tau)$ represents the TRF of the $i$th feature at vertex $j$ and time lag $\tau$, and $\varepsilon^{(j)}(t)$ is the residual error. The model was trained using ridge regression with a normalized regularization parameter, minimizing the cost function

$$\min_w \|Y^{(j)} - Xw^{(j)}\|^2 + \frac{\lambda}{\langle \mathrm{eig}(X^\top X) \rangle} \|w^{(j)}\|^2, \tag{A3}$$

in which $X$ is the matrix of time-lagged features, $Y^{(j)}$ the measured MEG signal at vertex $j$, $\lambda$ the regularization parameter, and $\langle \mathrm{eig}(X^\top X) \rangle$ the mean eigenvalue of $X^\top X$, which normalizes the regularization strength across feature sets. The TRFs comprised 200 time lags between $-500$ and 1,500 ms at a sampling rate of 100 Hz. We tested regularization parameters $\lambda \in \{10^{-7}, 10^{-5}, 10^{-3}, 10^{-2}, 10^{-1}, 1, 10, 10^2, 10^3, 10^5, 10^7\}$ and used $\lambda = 100$ for all models, conditions, and participants.

### A5. Features not included in the TRF analysis

The in-depth TRF analysis focused on one feature per level of processing: the envelope spectrogram for the acoustic level, the onsets for the phoneme/viseme level, and phoneme and viseme surprisal for the linguistic level. The envelope onsets were only included in the models to control for related acoustic processing. The visual features (mouth opening and landmark motion) served mainly as control features that accounted for responses to the low-level visual properties of the stimulus. Cohort entropy was included in the phoneme- and the viseme-surprisal model to capture a further aspect of predictive processing, the uncertainty about the identity of the current word [8]. In this way, the prediction accuracies of these models reflect linguistic predictive processing more completely, and the surprisal TRFs are estimated while accounting for responses related to cohort entropy. The resulting entropy TRFs were very similar to those obtained for surprisal. They were not analyzed further, as we focused on surprisal, which quantifies how well each phoneme or viseme was predicted.

### A6. Decomposition of the TRFs into Gaussian components

We decomposed each population-level TRF magnitude, separately for each feature, ROI, and condition, into Gaussian components, which enabled us to identify independent peaks that overlapped. Representing TRF components by Gaussian functions is in line with previous work that modeled auditory TRFs over a dictionary of Gaussian kernels whose width was matched to the auditory M50 and M100 responses [10]. The fitting procedure, a baseline plus a selected number of Gaussian peaks with constrained widths, is analogous to the parameterization of neural power spectra [11].

The TRF was modeled as a linear baseline plus either one or two Gaussian functions, with widths (standard deviations) between 15 and 150 ms. The parameters were estimated by least-squares fitting, combining a global optimization through differential evolution with a subsequent local optimization. The model with two components was selected if it improved the Bayesian information criterion (BIC) by at least 10, if the two components were separated by at least 30 ms, and if the smaller component had at least 8% of the amplitude of the larger one; otherwise, the model with one component was used.

The peak latencies of the individual participants were determined by fitting the same model, with the number of components identified at the population level, to each participant's TRF, while constraining the center of each Gaussian component to within $\pm 80$ ms of the corresponding population-level latency. The individual peak amplitudes were obtained as the maximum of the TRF magnitude within $\pm 80$ ms of the population-level peak latency of the respective condition.

In the visual-associated ROIs, the population-level TRF of viseme surprisal was decomposed in the same way between 50 and 600 ms, separately for each ROI and condition. Of the identified components, the one at whose center the fitted curve was highest was taken as the peak. This latency was used for both surprisal features of the respective ROI and condition. To compare the timing across all four ROIs, the same procedure was applied to the auditory-associated ROIs in the Video condition.

**Table A1.** Gain in prediction accuracy $\Delta r$ of the four models over their noise models in the auditory-associated ROIs (Fig. 3*A* of the main text). For each condition, the table gives the mean $\Delta r$ across participants ($\times 10^{-3}$), Cohen's $d_z$, and the FDR-corrected $p$-value of a one-sided one-sample $t$-test of $\Delta r > 0$. The rm-ANOVA with the factors condition and ROI was computed separately for each model ($F$-values with 2 and 38 degrees of freedom); pairwise comparisons between the conditions (paired-sample $t$-tests, FDR-corrected) were only computed after a significant effect of condition. n.t.: not tested.

| | | $\Delta r$ ($\times 10^{-3}$); $d_z$; $p_{\mathrm{FDR}}$ | | | Pairwise comparison: $d_z$; $p_{\mathrm{FDR}}$ | | | rm-ANOVA: $F_{2,38}$; $p$; $\eta_p^2$ | |
| --- | --- | --- | --- | --- | --- | --- | --- | --- | --- |
| Model | ROI | $\mathrm{AV_c}$ | $\mathrm{AV_i}$ | A | $\mathrm{AV_c} - \mathrm{AV_i}$ | $\mathrm{AV_c} - \mathrm{A}$ | $\mathrm{AV_i} - \mathrm{A}$ | Condition | Condition × ROI |
| Base | early aud. | 114; 4.16; <0.001 | 99; 3.99; <0.001 | 100; 3.48; <0.001 | 0.63; 0.022 | 0.81; 0.010 | −0.08; 0.738 | 5.75; 0.007; 0.23 | 2.00; 0.149; 0.10 |
| | higher aud. | 98; 3.99; <0.001 | 89; 4.34; <0.001 | 86; 3.81; <0.001 | 0.35; 0.205 | 0.70; 0.017 | 0.14; 0.650 | | |
| Onset | early aud. | 0.41; 1.66; <0.001 | 0.19; 0.75; 0.002 | 0.16; 1.18; <0.001 | 0.70; 0.012 | 1.03; 0.001 | 0.10; 0.807 | 8.45; 0.001; 0.31 | 0.76; 0.474; 0.04 |
| | higher aud. | 0.34; 1.24; <0.001 | 0.13; 0.62; 0.006 | 0.13; 0.73; 0.002 | 0.65; 0.013 | 0.69; 0.012 | 0.00; 0.985 | | |
| Phoneme surprisal | early aud. | 0.29; 1.01; <0.001 | 0.35; 0.85; 0.001 | 0.32; 1.03; <0.001 | n.t. | n.t. | n.t. | 0.14; 0.866; 0.01 | 0.24; 0.786; 0.01 |
| | higher aud. | 0.24; 0.84; 0.001 | 0.28; 0.66; 0.004 | 0.28; 0.90; 0.001 | n.t. | n.t. | n.t. | | |
| Viseme surprisal | early aud. | 0.30; 1.08; <0.001 | 0.32; 0.79; 0.001 | 0.28; 0.91; 0.001 | n.t. | n.t. | n.t. | 0.01; 0.995; 0.00 | 1.26; 0.296; 0.06 |
| | higher aud. | 0.24; 0.90; 0.001 | 0.23; 0.53; 0.014 | 0.27; 0.88; 0.001 | n.t. | n.t. | n.t. | | |

**Table A2.** Population-level peak latencies (ms) of the TRFs in the auditory-associated ROIs for the $\mathrm{AV_c}$, $\mathrm{AV_i}$, and A conditions, obtained from the Gaussian decomposition of the TRF magnitudes. –: peak not identified.

| | | $\mathrm{AV_c}$ | | $\mathrm{AV_i}$ | | A | |
| --- | --- | --- | --- | --- | --- | --- | --- |
| Feature | Peak | early aud. | higher aud. | early aud. | higher aud. | early aud. | higher aud. |
| Envelope | early | 119 | 119 | 122 | 125 | 123 | 121 |
| | late | 220 | 241 | 271 | 262 | 255 | 234 |
| Phoneme/viseme onsets | early | 168 | 175 | 207 | 215 | 250 | 234 |
| | late | 322 | 326 | 364 | 375 | 423 | 427 |
| Viseme surprisal | early | 193 | 180 | 222 | 229 | 256 | 266 |
| | late | 333 | 325 | 358 | 357 | 436 | 437 |
| Phoneme surprisal | early | 191 | 195 | – | 126 | – | – |
| | late | 333 | 339 | 296 | 332 | 295 | 310 |

**Table A3.** Shifts of the individual peak latencies between the conditions in the auditory-associated ROIs (ms; mean ± SD across participants). Positive values denote a later peak in the first-named condition. For each feature, ROI, and peak, an rm-ANOVA with the factor condition was computed ($F$-values with 2 and 38 degrees of freedom); pairwise comparisons (paired-sample $t$-tests, FDR-corrected across all features, ROIs, and peaks) were only computed after a significant ANOVA. The statistics of the pairwise comparisons below each feature apply to all values in the respective column unless stated otherwise. n.s.: not significant; n.t.: not tested because the ANOVA was not significant; –: peak not identified in at least one of the conditions.

| Feature | ROI | Peak | $AV_i - AV_c$ | $A - AV_c$ | $A - AV_i$ | rm-ANOVA: $F_{2,38}$; $p$; $\eta_p^2$ |
|---|---|---|---|---|---|---|
| Envelope | early aud. | early | n.t. | n.t. | n.t. | 1.47; 0.242; 0.07 |
| | | late | $+37 \pm 58$ | $+31 \pm 55$ | n.s. | 5.72; 0.007; 0.23 |
| | higher aud. | early | n.t. | n.t. | n.t. | 0.13; 0.877; 0.01 |
| | | late | n.s. | n.s. | $-25 \pm 48$ | 3.46; 0.042; 0.15 |
| *Pairwise: early aud.:* $p_{FDR} = 0.014$, $d_z = 0.63$ ($AV_i - AV_c$) *and* $p_{FDR} = 0.027$, $d_z = 0.56$ ($A - AV_c$)*; higher aud.:* $p_{FDR} = 0.033$, $d_z = 0.53$ ($A - AV_i$). | | | | | | |
| Phoneme/viseme onsets | early aud. | early | $+38 \pm 46$ | $+81 \pm 49$ | $+43 \pm 58$ | 24.94; <0.001; 0.57 |
| | | late | $+43 \pm 49$ | $+111 \pm 44$ | $+68 \pm 45$ | 59.17; <0.001; 0.76 |
| | higher aud. | early | $+30 \pm 40$ | $+51 \pm 45$ | $+21 \pm 46$ (n.s.) | 14.04; <0.001; 0.43 |
| | | late | $+44 \pm 37$ | $+114 \pm 35$ | $+70 \pm 39$ | 96.58; <0.001; 0.84 |
| *Pairwise:* $AV_i - AV_c$*: all* $p_{FDR} \leq 0.004$, $d_z \geq 0.76$; $A - AV_c$*: all* $p_{FDR} < 0.001$, $d_z \geq 1.15$; $A - AV_i$: $p_{FDR} \leq 0.005$, $d_z \geq 0.74$*, except for the early peak in the higher auditory ROI* ($p_{FDR} = 0.062$). | | | | | | |
| Viseme surprisal | early aud. | early | $+23 \pm 38$ | $+62 \pm 27$ | $+39 \pm 41$ | 30.65; <0.001; 0.62 |
| | | late | $+30 \pm 30$ | $+111 \pm 37$ | $+81 \pm 50$ | 82.52; <0.001; 0.81 |
| | higher aud. | early | $+45 \pm 35$ | $+88 \pm 47$ | $+44 \pm 48$ | 40.98; <0.001; 0.68 |
| | | late | $+32 \pm 29$ | $+112 \pm 43$ | $+79 \pm 41$ | 91.78; <0.001; 0.83 |
| *Pairwise:* $AV_i - AV_c$ *and* $A - AV_c$*: all* $p_{FDR} \leq 0.016$, $d_z \geq 0.62$; $A - AV_i$*: all* $p_{FDR} \leq 0.001$, $d_z \geq 0.91$. | | | | | | |
| Phoneme surprisal | early aud. | early | – | – | – | – |
| | | late | $-37 \pm 45$ | $-46 \pm 63$ | n.s. | 8.03; 0.001; 0.30 |
| | higher aud. | early | $-68 \pm 51$ | – | – | – |
| | | late | n.t. | n.t. | n.t. | 3.09; 0.057; 0.14 |
| *Pairwise: early aud., late peak:* $p_{FDR} = 0.002$, $d_z = 0.84$ ($AV_i - AV_c$); $p_{FDR} = 0.005$, $d_z = 0.73$ ($A - AV_c$); $p_{FDR} = 0.505$ ($A - AV_i$). *Higher aud., early peak (identified only in* $AV_c$ *and* $AV_i$*, direct comparison without ANOVA):* $p_{FDR} < 0.001$, $d_z = 1.34$. | | | | | | |

**Table A4.** Comparison of the individual peak amplitudes between the conditions in the auditory-associated ROIs. Pairwise comparisons give Cohen's $d_z$ and the FDR-corrected $p$-value of paired-sample $t$-tests (FDR correction across all features, ROIs, and peaks); positive $d_z$ denote a larger amplitude in the first-named condition. For each feature, ROI, and peak, an rm-ANOVA with the factor condition was computed ($F$-values with 2 and 38 degrees of freedom); pairwise comparisons were only computed after a significant ANOVA, except for peaks identified in only two conditions, which were compared directly. n.t.: not tested because the ANOVA was not significant; –: peak not identified in at least one of the conditions.

| | | | Pairwise comparison: $d_z$; $p_{FDR}$ | | | |
|---|---|---|---|---|---|---|
| Feature | ROI | Peak | $AV_c - AV_i$ | $AV_c - A$ | $AV_i - A$ | rm-ANOVA: $F_{2,38}$; $p$; $\eta_p^2$ |
| Envelope | early aud. | early | 0.53; 0.051 | 0.58; 0.034 | −0.07; 0.789 | 4.76; 0.014; 0.20 |
| | | late | 0.48; 0.069 | 0.50; 0.064 | −0.11; 0.706 | 4.07; 0.025; 0.18 |
| | higher aud. | early | 0.61; 0.027 | 0.76; 0.010 | 0.09; 0.749 | 6.97; 0.003; 0.27 |
| | | late | n.t. | n.t. | n.t. | 1.89; 0.165; 0.09 |
| Phoneme/viseme onsets | early aud. | early | 1.43; <0.001 | 0.97; 0.002 | −0.24; 0.391 | 15.92; <0.001; 0.46 |
| | | late | 1.42; <0.001 | 1.51; <0.001 | −0.05; 0.851 | 28.31; <0.001; 0.60 |
| | higher aud. | early | 1.62; <0.001 | 0.93; 0.002 | −0.27; 0.343 | 15.88; <0.001; 0.46 |
| | | late | 1.72; <0.001 | 1.60; <0.001 | −0.04; 0.851 | 37.14; <0.001; 0.66 |
| Viseme surprisal | early aud. | early | 0.75; 0.010 | 0.45; 0.087 | −0.22; 0.448 | 5.41; 0.009; 0.22 |
| | | late | 0.62; 0.026 | 0.67; 0.018 | 0.12; 0.697 | 5.71; 0.007; 0.23 |
| | higher aud. | early | 0.62; 0.026 | 0.26; 0.358 | −0.43; 0.099 | 4.25; 0.022; 0.18 |
| | | late | 0.84; 0.005 | 0.56; 0.041 | −0.12; 0.697 | 6.06; 0.005; 0.24 |
| Phoneme surprisal | early aud. | early | – | – | – | – |
| | | late | 0.93; 0.002 | 0.69; 0.015 | −0.14; 0.656 | 8.62; 0.001; 0.31 |
| | higher aud. | early | 1.11; 0.001 | – | – | – |
| | | late | 0.79; 0.008 | 0.70; 0.015 | −0.15; 0.620 | 7.64; 0.002; 0.29 |

**Table A5.** Population-level peak latencies (ms) of the viseme-surprisal TRFs in the visual-associated ROIs for the $AV_c$ and V conditions and, for comparison, in the auditory-associated ROIs for the V condition (Fig. 6 *C*, *D*, and *G* of the main text). The latencies were obtained from the Gaussian decomposition of the TRF magnitudes between 50 and 600 ms; in the visual-associated ROIs, they were used for both surprisal features.

| ROI | $AV_c$ | V |
| --- | --- | --- |
| Early visual | 171 | 161 |
| Higher visual | 331 | 157 |
| Early auditory | – | 348 |
| Higher auditory | – | 478 |

[6] Jason Heeris. Gammatone filterbank toolkit, 2013.
